# Do *Osmia bicornis* (Megachilidae) bees tailor pollen diversity and chemistry differently for male and female offspring?

**DOI:** 10.64898/2026.12.11.773454

**Authors:** Kavya Prabhakar, Carlos Martel, Philip C. Stevenson

**Author notes:** Corresponding author: C. Martel.

## Abstract

Solitary bees, the most important animal pollinators, support the reproduction of approximately 75% of flowering plants, yet their nutritional requirements are poorly studied. Unlike progressive feeding in social bees, solitary bee larvae complete their development on a single provision provided by the mother, sealed within its brood cell, making maternal foraging an important nutritional decision for her offspring. In the red mason bee, *Osmia bicornis*, it is well known that females are larger than males, yet sex-biased maternal investments have been understood primarily only in terms of food quantity. Whether it also extends to sterol nutrients is still unknown. Our study compares adult body mass, pollen-grain composition and sterol profiles between male and female diets and bees, using microscopy and liquid chromatography–mass spectrometry to understand their sterol chemistry. The results revealed that females were substantially heavier than males, but pollen-grain composition did not differ between sex-associated diets. The sterol composition, however, differed, with females having more variability in their sterol mixtures. Cycloartenol and cholesterol occurred at higher relative proportions in female-associated provisions, but only cycloartenol was also more strongly represented in female tissues. The sterolome in pollen and bees were substantially different, indicating that the sterolome of the bee does not simply reproduce its pollen diet. These findings suggest sex-associated sterol chemistry as an additional axis for understanding bee nutrition in *O. bicornis*, which is otherwise understudied. More broadly, our study shows that assessing floral resources by abundance alone overlooks chemical variation that may be important for solitary-bee development and reproduction.

## Introduction

Plant–pollinator interactions ecologically represent one of the most crucial types of plant-animal relationships: in the absence of pollinators, many plants would fail to produce seeds and reproduce and without pollen and nectar from plants, many animal populations would diminish, leading to cascading repercussions for other species (Kearns et al., 1998). Approximately 90% of angiosperms are animal pollinated (Tong et al., 2023) and around 75% of the most important food crops benefit from it (Klein et al., 2007). Pollination is thus essential for maintaining biodiversity, ensuring food production and maintaining good ecosystem health (Pardo & Borges, 2020)

Bees are the most valuable group of pollinators worldwide, visiting over 90% of the world’s essential crop varieties (Potts et al., 2016). While studies on bee nutrition have primarily focused on social bees such as the domesticated *Apis mellifera* and the wild *Bombus* spp., most bee species are solitary and show distinct reproductive and provisioning behaviours (Danforth et al., 2019; Martel et al., 2026). Solitary bees are great pollinators of diverse plant species as many of them are specialists. Hence, studying the nutritional ecology of solitary bees is essential for understanding how alterations in floral resources affect their growth and reproduction.

Contrary to the feeding patterns observed in social bees, female O. *bicornis* make the brood cell by depositing pollen and nectar before laying a solitary egg and sealing the compartment with mud. This makes the larva completely dependent on maternal pollen supply to finish development because no additional food is provided after cell closure (Filipiak, 2019a; Szentgyörgyi & Woyciechowski, 2013). Within this provision, the nectar provides the majority of dietary carbohydrates, and pollen offers proteins, amino acids, lipids, and micronutrients essential for growth and development (Lau et al., 2022; Nicolson, 2011; Roulston & Cane, 2000; Vaudo et al., 2015; Scofield & Mattila, 2015). Since the development of bee larvae is entirely dependent on this fixed pollen provision, understanding its chemical composition is important.

Among the lipid nutrients, sterols represent an important group of chemicals whose variations in pollen composition could affect the growth of bees. Insects typically lack the ability to complete de novo sterol synthesis and hence rely on dietary sterols or necessary sterol precursors (Behmer & Nes, 2003). Sterols play a role in membrane architecture and are precursors in the production of the ecdysteroid hormones, thereby connecting the availability of dietary sterols to growth, moulting, and metamorphosis processes.

The sterol composition available to a bee larva is strongly influenced by the botanical origin of its pollen diet (Baker et al., 2025; Zu et al., 2021). Pollen exhibits nutritional heterogeneity, with variations in its sterols across different plant taxa, resulting in specialised nutritional profiles for every bee species. For instance, Baker et al. (2025) identified 78 pollen sterols among 295 UK wildflower taxa, with only four present across all taxa, indicating that the floral composition of a brood supply significantly influences the dietary sterol profile.

This dietary need is noteworthy in *O. bicornis* due to the pronounced differences in developmental morphology and parental investment between male and female progeny. Females are typically bigger in size and have larger brood cells and more pollen, whereas males are smaller and are allocated smaller cells near the nest entrance (Seidelmann, 2014). Therefore, it is well known that maternal investment in quantitative terms of larval food provisioning is sex biased. Studies also show that both genders present differential nutritional needs. Filipiak (2019b) showed such sex-specific demands in *O. bicornis*, with females receiving pollen containing higher concentrations of zinc, phosphorus, and copper than males, as per their requirements. Recent research also suggests that pollen associated with males and females may comprise similar plant taxa, but in varying relative proportions, indicating that dietary differentiation linked to sex may arise from alterations in pollen blend composition rather than simply gathering pollen of entirely distinct plant taxa (Filipiak, 2024).

Furthermore, variations in the chemistry of brood supply do not inherently result in disparities in the sterols obtained by progeny. Bee-body sterol compositions differ from those found in their pollen supplies due to the selective absorption of dietary sterols rather than their unaltered transport (Yang et al., 2026; Baker et al., 2026). It is uncertain whether this biological decision maintains, enhances, or eliminates sex-related distinctions in maternal provisioning. Examining sterols in both food sources and bee tissues is crucial for assessing if sex-biased dietary chemistry results in sex-based differences in offspring.

The current research investigated whether sex-related differentiation takes place at both phases of maternal provisioning in *O. bicornis*: the sterol composition of the pollen provided in brood cells, hereafter referred to as diet, and the sterol composition later identified in bees. I hypothesised that the recognised sexual bias in maternal resource distribution encompasses not only the amount provided but also its botanical and chemical makeup. Due to the correlation between offspring sex, brood-cell location, and provisioning order in natural *O. bicornis* nests, the noted variations are construed as sex-related trends rather than conclusive proof that mothers deliberately choose specific pollen taxa or sterols for each gender.

## Methods and Materials

### Study system

The research was carried out using the red mason bee, *Osmia bicornis* (Linnaeus, 1758), a solitary, polylectic, cavity-nesting species. Experiments were performed from March to July 2026 at the Royal Botanic Gardens, Kew (RBG Kew).

Wooden nesting boxes (The Red Beehive Co. Ltd., Hampshire, UK) were set up in the gardens of RBG Kew, offering linear nesting spaces for *O. bicornis* females to naturally construct their nests. Cocoons sourced from *O. bicornis* nests maintained at RBG Kew were left in wooden nest boxes prior to the breeding season and allowed to emerge in natural environmental circumstances. After their emergence and mating, females foraged for pollen and nectar, established their nests naturally within the bee boxes and then laid eggs (Figure 1). No experimental alteration of floral resources was done; thus, brood provisions from each cell were completely representative of the mother’s choice of pollen and nectar.

**Figure 1.**
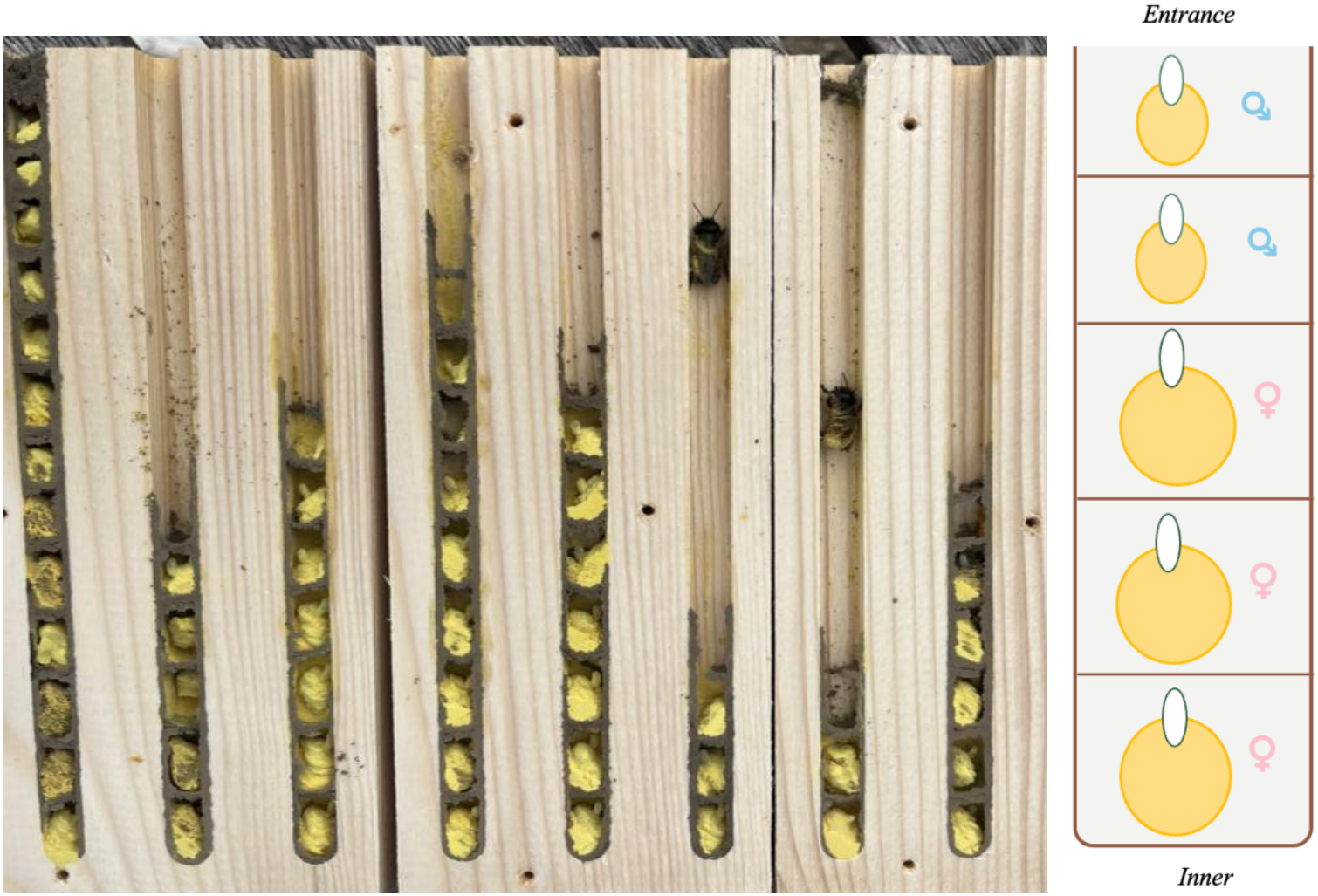
Osmia bicornis nest showing pollen-provisioned brood cells separated by mud partitions (left); visual representation of the nesting cavity (right).

### Brood-cell selection and assignment of sex

Brood cells were inspected daily for newly deposited eggs throughout the nesting phase. After oviposition, a sterile microspatula was used to carefully remove pollen from the egg’s pollen supply. Brood cells were classified into male-associated or female-associated groups based on two consistent traits: their location within the linear nest and their length. Prior to the collection of pollen, the length of the brood cells was assessed with a ruler. Cells positioned near the nest entrance were often 1.0 cm in length, while cells found deeper within the nesting cavity were 1.2 cm long. The former were categorised as male-associated and the latter as female-associated.

This categorisation was based on the known nesting behaviour of *O. bicornis,* where female progeny is typically assigned to bigger, more internally situated brood chambers, while male progeny is designated to smaller cells closer to the nest entrance (Seildelmann, 2014).

The dimensions and placement were notably consistent in the analysed nests: 1.0 cm cells were prevalent near the entrance, while 1.2-cm cells were found in the back of the cavity, with merely about two positional/size anomalies noted among nearly 50 cells assessed (Figure 2). Cells lacking a definitive designation due to unclear position and dimensions were omitted from sampling.

**Figure 2.**
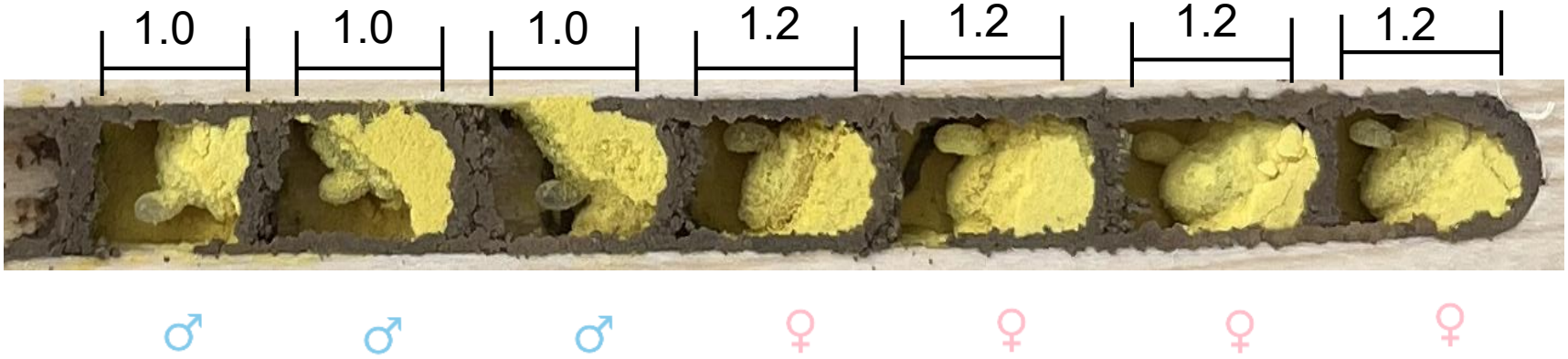
Classification of *O. bicornis* brood cells by position and size (nest entrance at left): smaller outer cells were designated male-associated and larger inner cells female-associated.

### Experimental sampling design

Pollen samples were collected from around six nest-box units, each having many nesting rows positioned on both sides of the box. Selection of cells across rows and nesting cavities spread sampling across nests rather than concentrating collection in one sequence. A total of 30 brood provisions were sampled, consisting of 15 cells associated with males and 15 cells associated with females. Each brood cell represented a singular biological replicate (n = 15 for each sex category). Pollen was extracted separately from each chosen provision via a microspatula and preserved separately in labelled microcentrifuge tubes until further analysis. These samples were freeze-dried using a LyoDry Midi (MechaTech Systems, UK) for 72 hours prior to analytical subsampling. Two separate 10 mg subsamples were then weighed from each provision: one for sterol analysis via liquid chromatography-mass spectrometry (LC-MS), and the other for pollen microscopy.

### Bee samples for sterol analysis

In addition to pollen, adult *O. bicornis* bees were studied to understand sex-associated differences in sterolome of the bee tissues. Adult *O. bicornis* were collected from cocoons produced in nesting bee boxes at RBG Kew in 2025. These individuals were sampled independently of the brood provisions analysed in this study. 25 bees per sex were distinguished and categorised based on morphological characteristics like antennae, horns, weight and size of the bees and cocoons (Rogers et al., 2016; Szentgyörgyi & Woyciechowski, 2013; Van Eeckhoven et al., 2022). Bees were first removed from their cocoons and freeze-dried for 72 h. After drying weights of the bees were recorded.

### Sample preparation for extraction of the lipidic components

Pollen (10 mg per treatment) and bees were transferred to microcentrifuge tubes filled with GCTU to ensure bees were fully submerged. Tubes with bees were frozen at -80°C before being transferred to the freeze-dryer for 72 hours. 1.0 and 4.0 mL of GCTU (Guanidine 6 M guanidinium chloride and thiourea 1·5 M) were added to both pollen and bee samples, respectively before homogenisation was done for bee samples using a hand-held Tissue Tearor (BioSpec Products, Inc. Model 985370). Samples were then transferred to the -20°C freezer.

Solutions of homogenised samples (50 μL) were combined with internal standards (150 μL, d7-cholesterol in methanol at 0.1 mg/mL for pollen samples and 0.01 mg/mL of bee samples), DMT (500 μL, dichloromethane: methanol: triethylammonium chloride 3:1:0.002 v/v/w), and water (500 μL, ddH_2_O) using a pipette (Eppendorf Research Plus pipette 1000 μL fixed volume) before they were agitated and centrifuged (500g, 2 min) using a Genevac EZ-2 Personal Evaporator EZ2 STD. 50 μL of the solution was transferred to microcentrifuge tubes and left in the fume hood to dry. 20 μL of methanol (LC-MS quality) was used to re-dissolve the dried films of bee and pollen samples, which were closed with a septum cap.

### Liquid Chromatography-Mass Spectrometry (LC-MS)

Mass spectra were obtained using a Thermo Scientific Orbitrap Fusion mass spectrometer equipped with an Atmospheric Pressure Chemical Ionisation (APCI) probe and integrated with a Thermo Scientific Vanquish liquid chromatography system (Thermo Scientific, UK). A Thermo Scientific Hypersil GOLD LC-MS C18 column (50 × 2.1 mm, 1.9 μm particle size; Thermo Scientific, UK), maintained at 55°C for all analyses, was used for Chromatographic separations. A 1 μL aliquot of the samples was injected, with a mobile phase flow rate set at 0.60 mL/min.

The eluents consisted of A (methanol, LC-MS grade) and B (double-distilled, deionised water). The sterol chromatography protocol involved a gradient of 16% B from 0 to 11 minutes, followed by a shift to 0% B from 11.1 to 16.4 minutes, and then returned to 16% B from 16.5 to 19 minutes. The total duration of each sample run, including transitions and washing steps, was 20 minutes. Mass spectrometric data were acquired in positive ionisation mode via APCI, operating at a resolution of 120,000. The spray voltage was set to 2.86 kV, with sheath nitrogen gas flows of 45 (sheath), 5 (auxiliary), and 1 (sweep) arbitrary units. The ion transfer tube and vaporiser temperatures were maintained at 300°C and 350°C, respectively. The mass acquisition range was calibrated to m/z 197–500, with the lower limit adjusted to detect the fluoranthene cation (m/z 202.077), which served as the internal mass calibration reference. This measurement was accomplished within a mass variance of less than 1 ppm.

To prepare for the run, both samples and external standards were first arranged in the trays. Samples were randomised among themselves, while sterol external standards were run sequentially, beginning with the least concentrated standard. The autosampler temperature was maintained at 15 °C throughout the entire run.

### Pollen microscopy

To prepare the main stock, 10 mg of pollen specimen was dissolved in 1 mL of methanol. Each stock was vortexed before subsampling to homogenise the sample and resuspend the pelleted pollen grains. 300 μL of the sample was taken from the main stock and diluted in 600 μL of ethanol and stained with 100 μL of safranin dye. This was introduced into a hemocytometer slide and analysed at ×100 and ×200 magnification. The stock suspension was vortexed before loading the samples on the slide to reduce discrepancies caused by the sedimentation of pollen grains.

The averages of the three technical replicates were calculated to derive a single estimate of pollen abundance for each biological replicate. Pollen density was consequently articulated as the average quantity of grains documented per standardised counting region.

### Statistical analyses

All statistical analyses were conducted in R (version 4.5.2 (2025-10-31)). Adult body mass was compared between sexes using a Wilcoxon rank-sum test because the female mass distribution departed from normality. Differences in pollen-abundance composition between male- and female-associated brood provisions were analysed using Welch’s two-sample t-test after testing model residuals for normality with the Shapiro-Wilk test, which did not depart significantly from normality.

Sterol composition was analysed using multivariate statistics. For data visualisation, Bray-Curtis dissimilarities were first calculated from the relative abundances of all quantified sterols. Non-metric multidimensional scaling (NMDS) was used to visualise differences among samples using the same Bray-Curtis dissimilarity index. The effect of sex on sterol composition was tested separately for pollen provisions and bee-body samples using permutational multivariate analysis of variance (PERMANOVA) with 10,000 permutations implemented using ‘adonis2’ in the ‘vegan’ package. Homogeneity of multivariate dispersion was assessed for each PERMANOVA using ‘betadisper’, with significance evaluated by permutation tests based on 10,000 permutations.

To assess differences between pollen provisions and bee bodies, the combined sterol dataset was additionally analysed using PERMANOVA including sample type, sex and their interaction. Where the interaction was not significant, an additive model containing sample type and sex was used to quantify their independent contributions to multivariate variation. Four focal sterols, cycloartenol, cholesterol, campesterol and β-sitosterol, were subsequently compared between sexes within pollen and bee-body datasets using Wilcoxon rank-sum tests. Campesterol, cholesterol and β-sitosterol were narrowed down for a detailed analysis owing to their well-studied nutritional relevance to bee development. Additionally, cycloartenol was included as an exploratory focal compound because preliminary LC-MS analysis indicated some sex-associated variation in its relative abundance. Because multiple sterols were tested within each sample type, P-values were adjusted using the Benjamini–Hochberg false-discovery-rate procedure. Statistical significance was evaluated at α = 0.05.

## Results

### Sexual size dimorphism

Male and female bees differed significantly in body mass (Figure 3). Females had a median body mass of 45.2 mg (range 25.7–104.1 mg; n = 25), whereas males had a median body mass of 19.3 mg (range 12.9–28.5 mg; n = 25). Body mass distributions significantly varied between sexes (Wilcoxon rank-sum test with continuity correction: W = 623, P < 0.0001), with females weighing significantly more than males.

**Figure 3.**
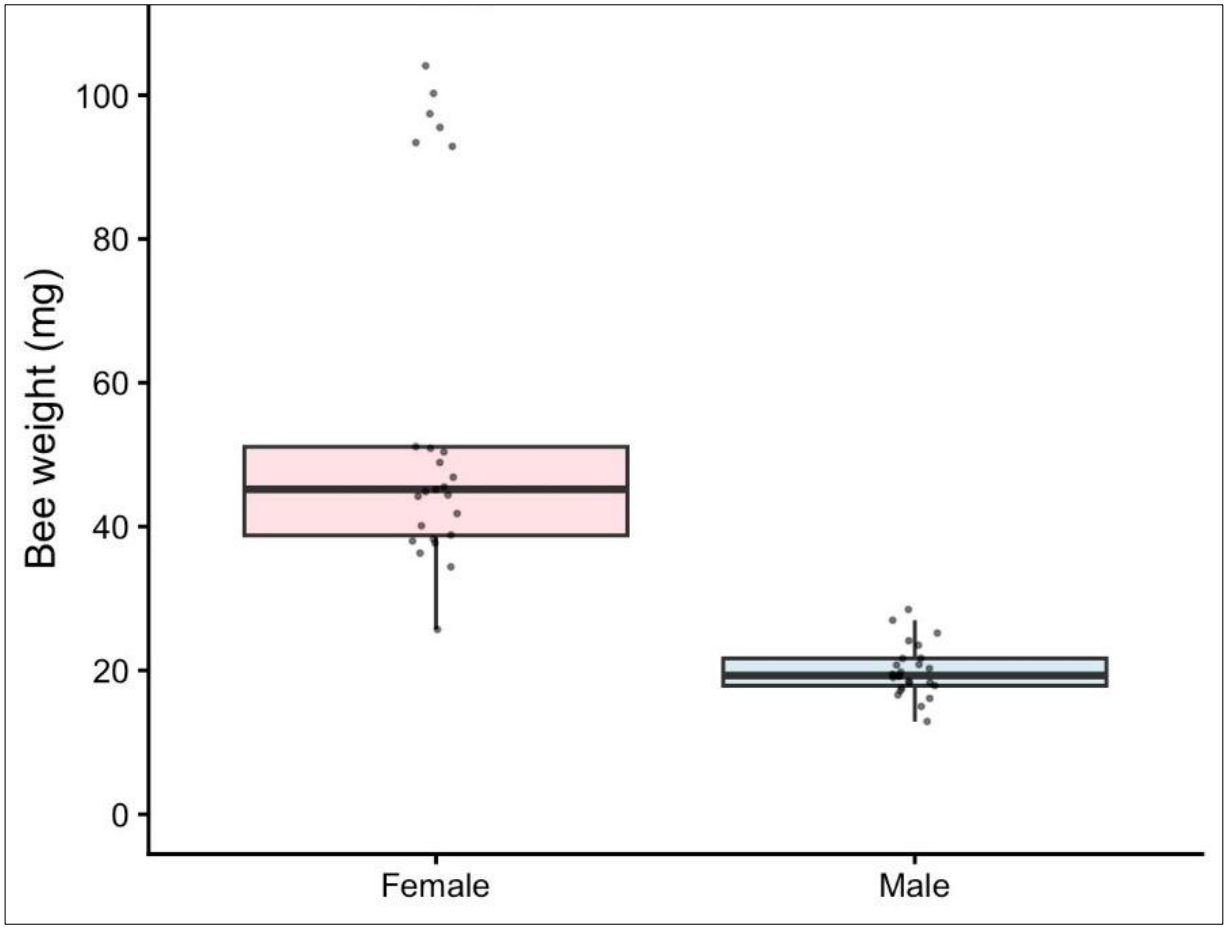
Distribution of body mass (mg) of male and female *O. bicornis* (n = 25/sex). Grey points represent individual bees.

### Pollen-grain density

Given the strong sexual size dimorphism, following analyses tested whether the pollen received by male and female offspring for their development also differed. There was no significant difference in mean pollen density between male- and female-associated pollen provisions (Figure 4). Female-associated pollen consisted of 10.29 ± 3.99 (mean ± SD, n = 15) pollen grains per counting square, while male-associated pollen had 9.49 ± 3.66 (mean ± SD, n = 15). A Welch two-sample t-test showed no difference in pollen grain density between sex categories (t = 0.572, df = 27.79, P = 0.57; mean difference = 0.80 grains per counting square, 95% CI = −2.07 to 3.67).

**Figure 4.**
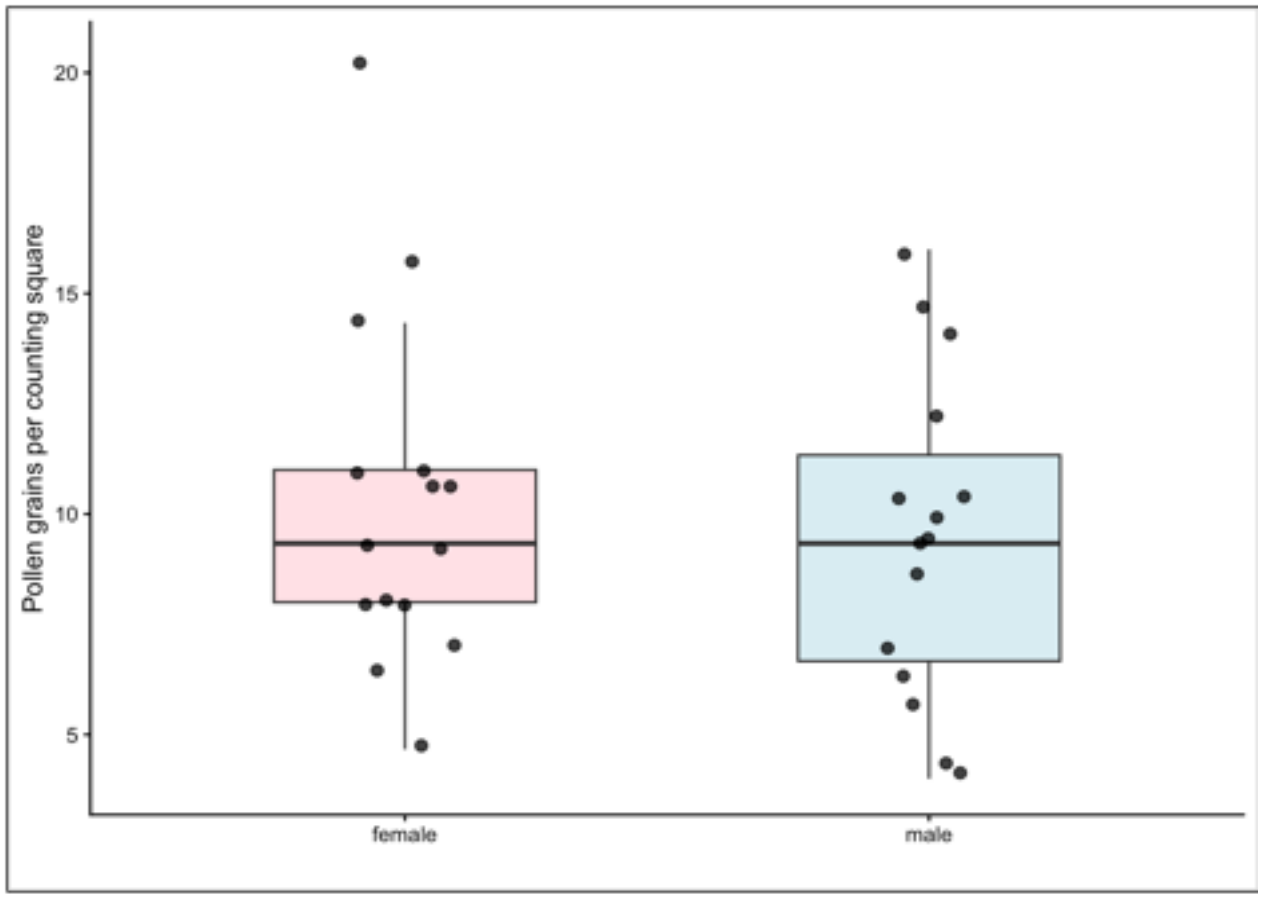
Pollen grain abundance provisioned in male and female cells of *O. bicornis* (n = 15/sex). Points represent individual diets. No significant difference in pollen grain abundance was detected between sexes (Welch t = 0.572, df = 27.79, P = 0.57).

### Sterol composition of pollen diets

PERMANOVA results indicate a significant difference in sterol composition between the sexes (Figure 5). Sterol content differed significantly between male- and female-associated pollen provisions (PERMANOVA, F = 3.130, R^2^ = 0.10, P = 0.04; n = 30). The NMDS yielded a low-stress representation of the Bray-Curtis dissimilarities (stress = 0.0978), revealing that female-associated provisions exhibited higher multivariate dispersion compared to male-associated provisions (PERMDISP, F = 17.56, P < 0.0001).

**Figure 5.**
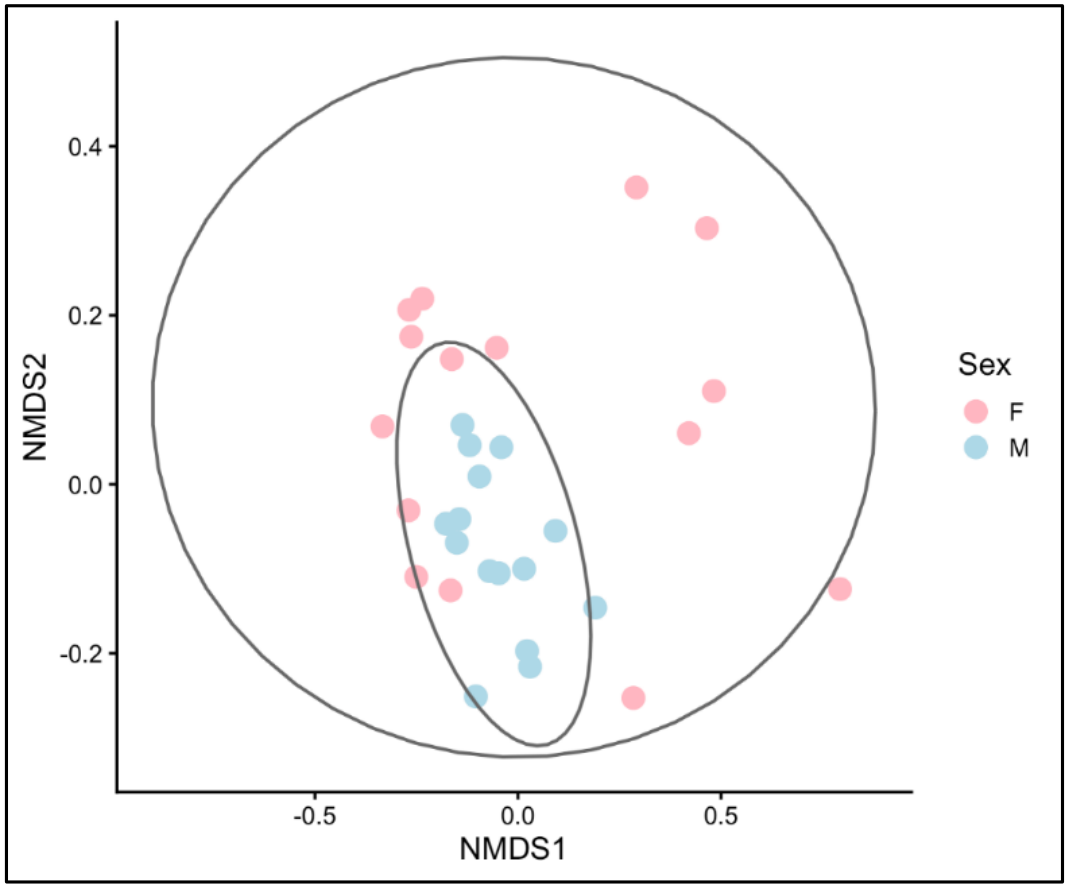
Non-metric multidimensional scaling (NMDS) plot of sterol composition in female and male diets (n = 15/sex), based on Bray-Curtis distances. Points represent individual diets and ellipses represent the distribution of each sex.

### Sex-associated differences in individual pollen sterols

Among the four focal sterols, cycloartenol showed sex-associated differences, with a higher relative proportion in female-associated than male-associated provisions (Wilcoxon rank-sum test, W = 157.5, P = 0.01) Cholesterol also differed significantly between sex categories (W = 161, P = 0.04), whereas no significant differences were detected for campesterol (W = 91, P = 0.384) or β-sitosterol (W = 134, P = 0.40) (Figure 6).

**Figure 6.**
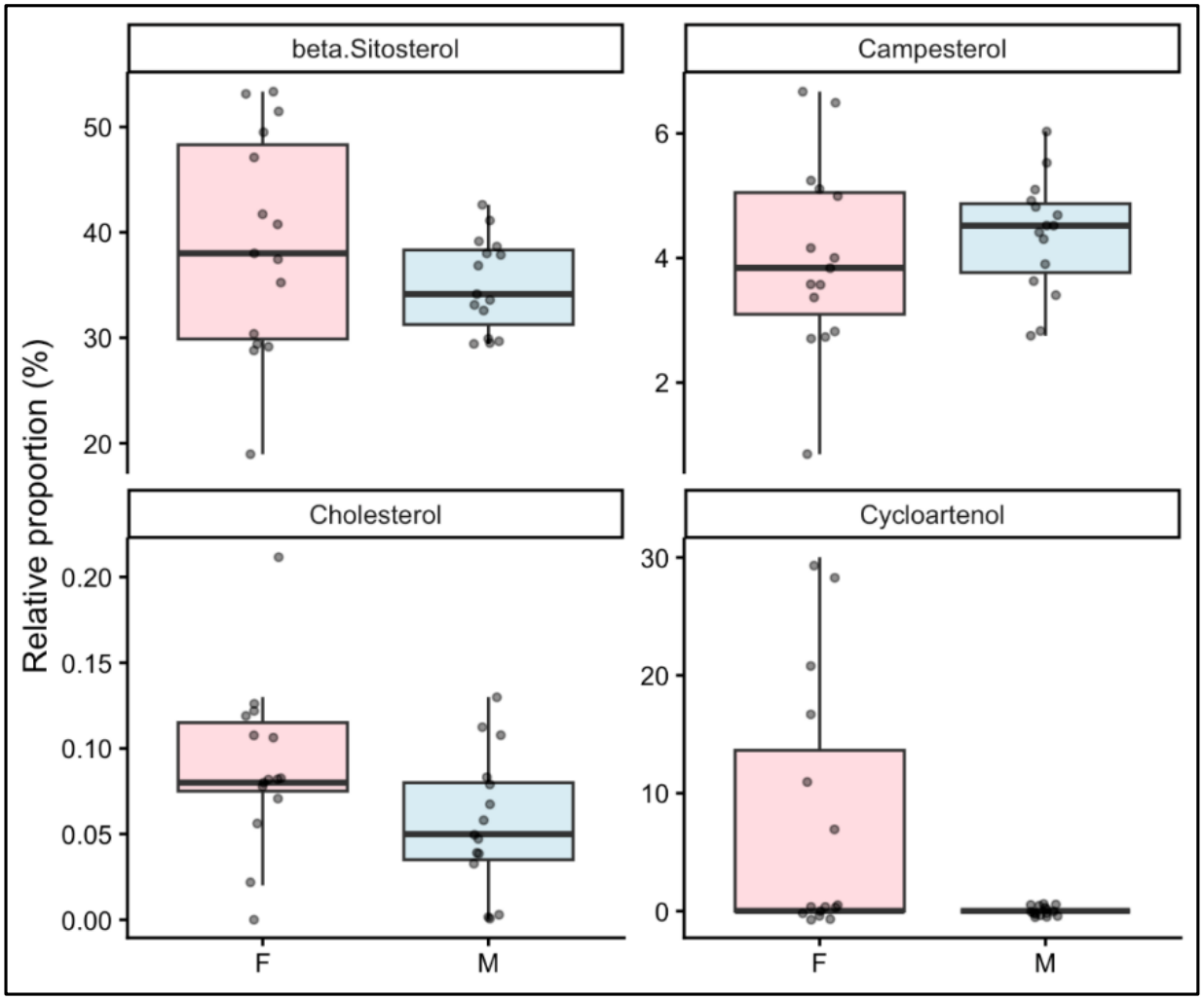
Relative proportions of β-sitosterol, campesterol, cholesterol and cycloartenol in female- and male-associated *O. bicornis* diets (n = 25/sex). Points represent individual diets.

### Sterol composition of bees

Given the differences in the sterol composition of pollen diets, sterol profiles were then studied in bee tissues to check for similar differences in the overall sterolome of the organism. The PERMANOVA test indicated a significant effect of sex on the sterolome in bee tissue with 6.6% of variation in multivariate sterol composition (F = 3.390, R^2^ = 0.07, P = 0.05, 10,000 permutations; n = 50; Figure 7). Males exhibit higher within-sex variability than females, and multivariate dispersion also varies across sexes (PERMDISP, F = 4.035, P = 0.048; mean distance to group median: males = 0.190, females = 0.109).

**Figure 7.**
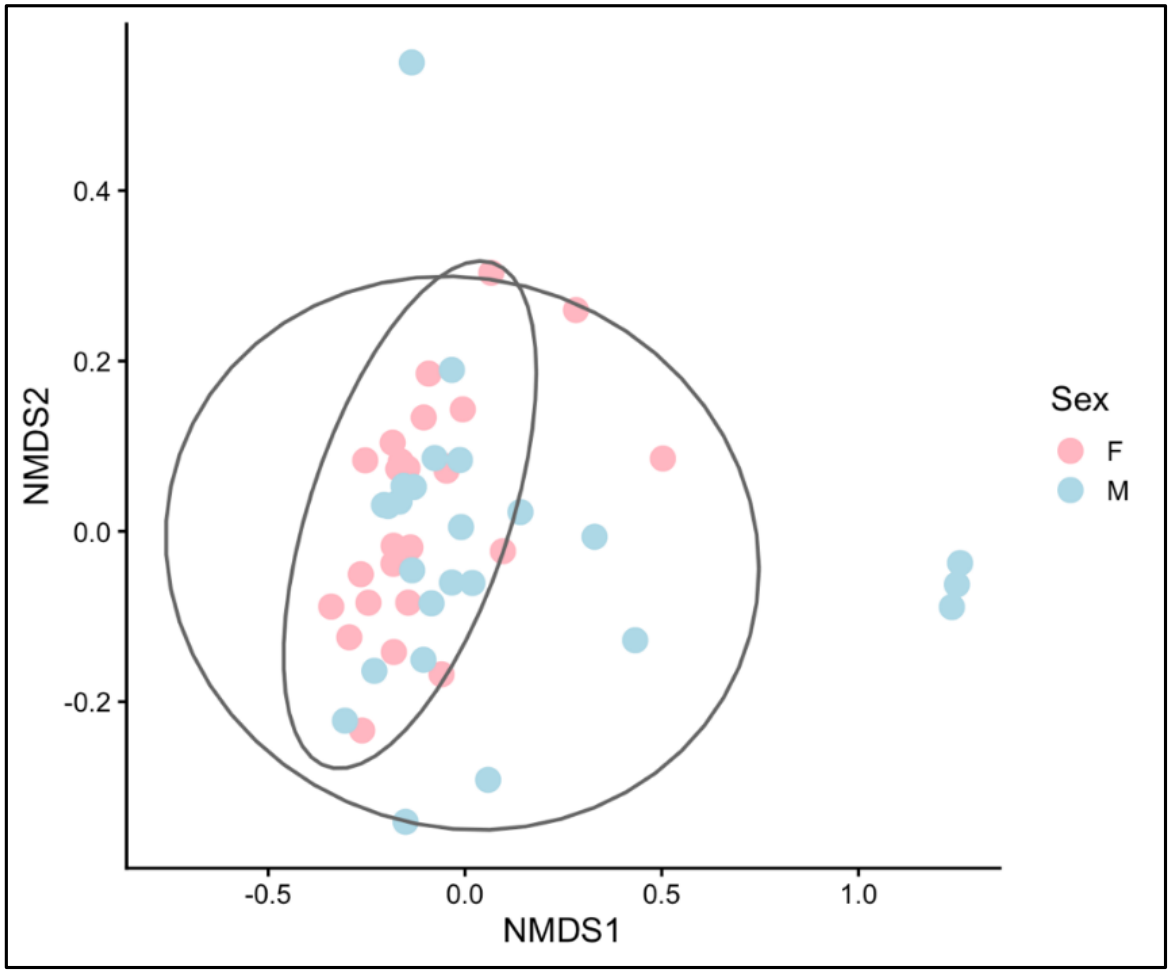
NMDS of sterol composition in female and male *O. bicornis* bees (n = 25 per sex), based on Bray-Curtis distances. Points represent individual bees and ellipses represent 90% confidence intervals.

### Sex-associated differences in individual bees

Individual sterols were subsequently examined to identify the compounds showing the strongest sex-associated patterns within bee-body profiles. Among the four focal sterols, cycloartenol was the only one showing the biggest difference between sexes, with a higher relative proportion in female than male bee bodies (Wilcoxon rank-sum test, W = 503, P = 0.0001; Figure 8). No significant sex-associated differences were detected for campesterol (W = 399, P = 0.095), cholesterol (W = 389, P = 0.14), or β-sitosterol (W = 252, P = 0.25). After sex-associated variations were defined independently in pollen and bees, the two sample types were combined to evaluate the overall relationship between dietary and organismal sterol composition.

**Figure 8.**
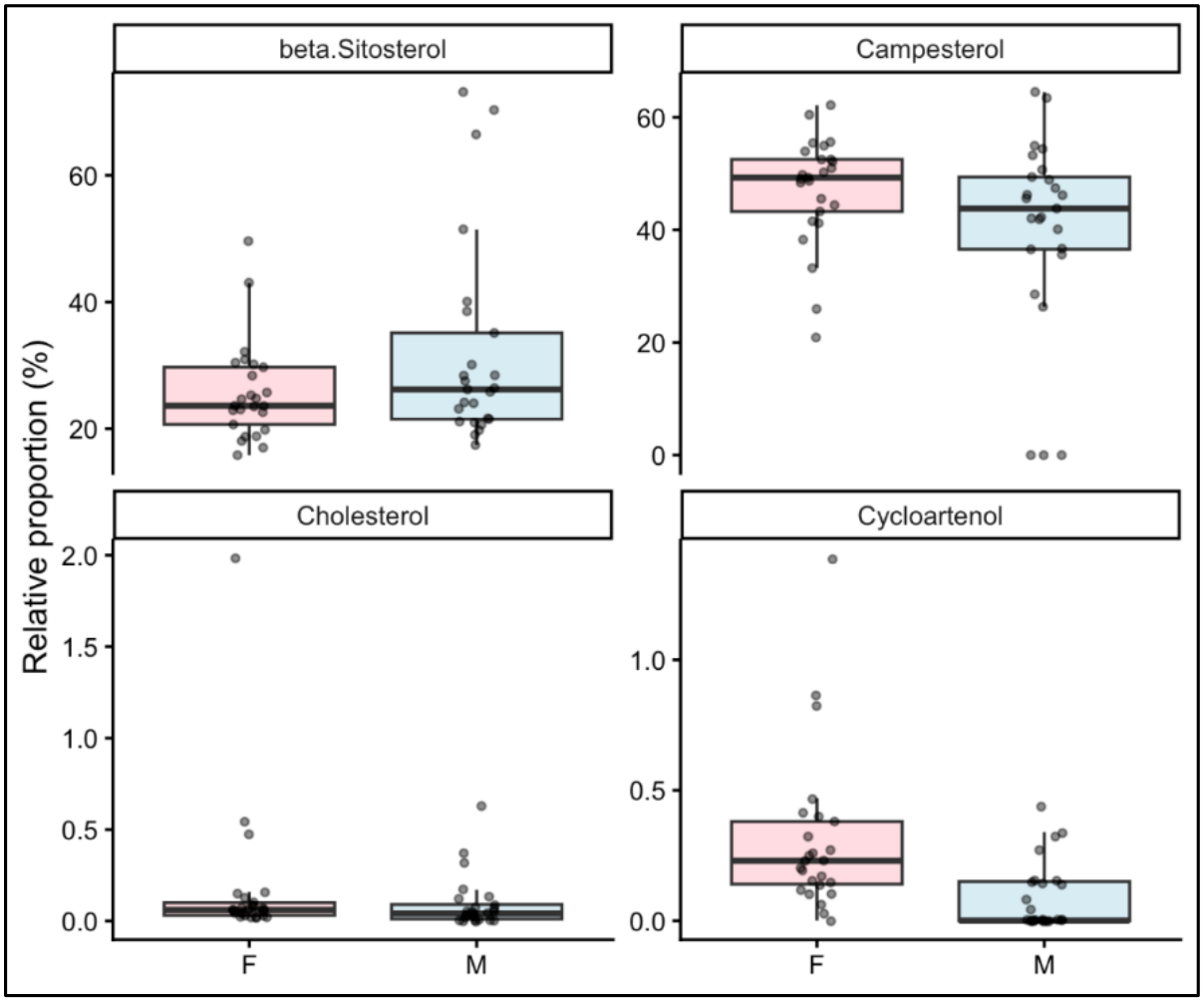
Relative proportions of β-sitosterol, campesterol, cholesterol and cycloartenol in female and male bees (n = 15/sex). Points represent individual bees.

### Sex-associated differences within pollen diets and bees

Sterol profiles differed markedly between pollen diets and bee samples (Figure 9), with the two sample types occupying distinct regions of the NMDS ordination. In contrast, male- and female-associated samples showed substantial overlap within each sample type. The two-dimensional ordination provided a low-stress representation of the Bray-Curtis dissimilarities (stress = 0.073).

**Figure 9.**
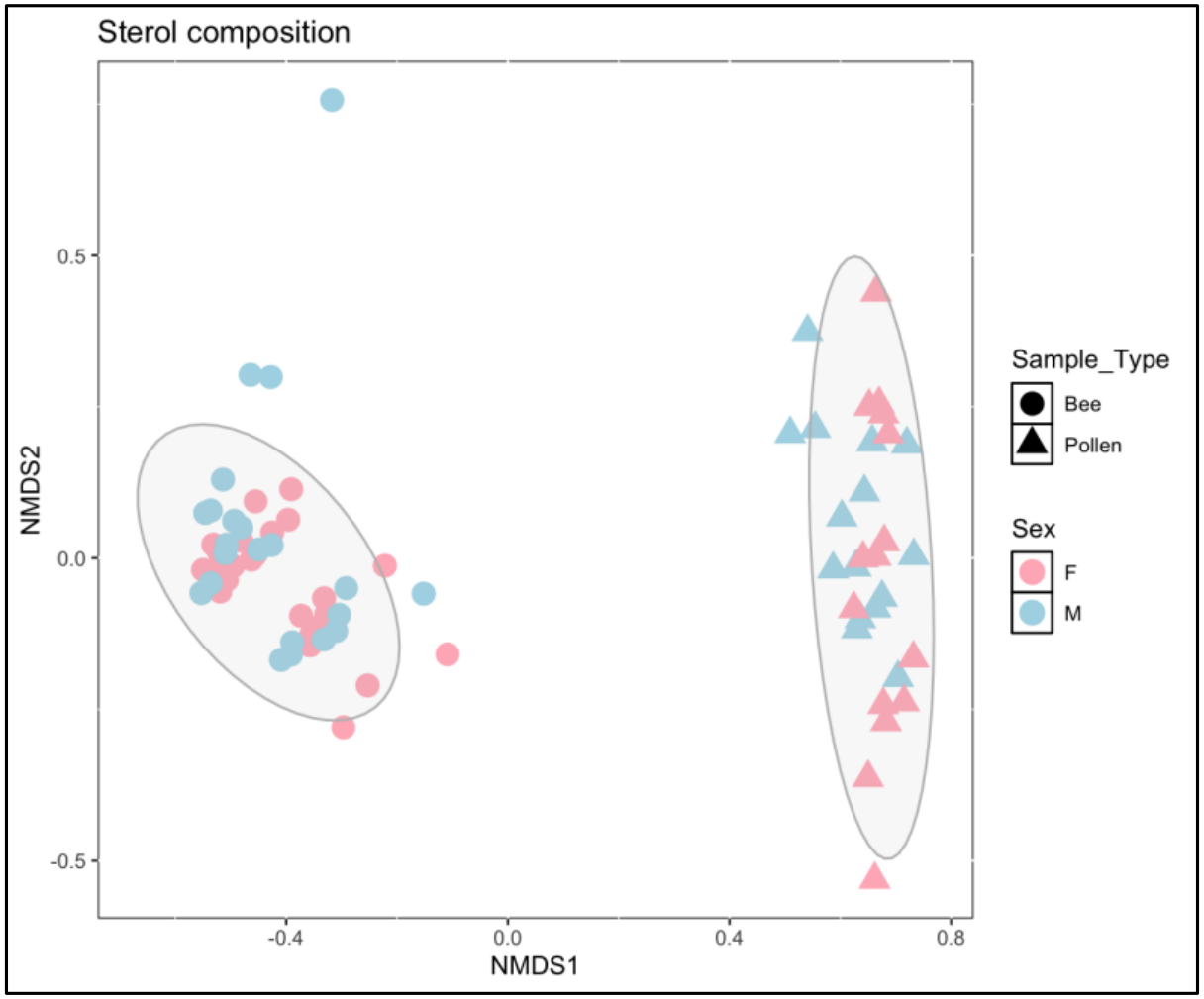
NMDS ordination of sterol composition in *O. bicornis* diets and bee samples based on Bray-Curtis dissimilarities. Points represent individual samples; shape denotes sample type and colour denotes the sex.

## Discussion

For *O. bicornis*, a mass-provisioning bee, the complete larval diet is determined prior to start of feeding. Hence, the pollen–nectar provision may not only be defined on how much food is supplied, but also on the nutrients contained in that food (Filipiak, 2019; Szentgyörgyi & Woyciechowski, 2013). This study tested both aspects in *O. bicornis* and additionally asked whether sex-associated differences in diets were also evident in adult bees. I found that females were significantly heavier than males, whereas pollen-grain density did not differ between male- and female-diet samples. Sterol composition, however, differed between the sex-associated groups and bees, despite substantial overlap within each sample type. Cycloartenol was the only sterol that differed consistently in both sample types and was significantly higher in concentration in female-diet and female bees

### Body mass and pollen-grain composition

The significant difference in body masses confirmed the biological basis for expecting unequal maternal investment between the sexes. Female adults weighed significantly more than males. This agrees with previous evidence that brood-provision mass strongly influences offspring body size in *O. bicornis* and was expected as females are larger than males (Radmacher & Strohm, 2010). This pattern also aligns with evidence that *O. bicornis* mothers adjust food allocation to maximise the fitness returns from producing sons and daughters of different sizes (Seidelmann, 2018). Pollen-grain density described a different feature of the provision. Although equal mass of pollen from each provision was collected, the provisions could have contained different numbers of grains because pollen size varies greatly among plant taxa (Hao et al., 2020).

However, no difference was detected, showing that male and female diets contained similar numbers of pollen grains per unit mass. This does not indicate equal total provisioning because complete provision mass was not measured, nor does it establish that the provisions were nutritionally equivalent. Broadly, the contrast demonstrates why provision quantity and nutritional composition should be treated as separate dimensions of maternal investment.

### Chemical analysis of the pollen diet

Our study revealed that the sterol content of male and female pollen diets varied. However, the NMDS did not separate the samples into two distinct groups for either gender. Given that both have similar fundamental nutritional needs, the significant overlap in ordination space is biologically anticipated, and the sex-associated nutritional differentiation is not entirely different in male and female diets. Nonetheless, many female diets exceed the space represented by male diets, suggesting they contained unique sterols absent from male provisions. Similar differentiation has been reported for other nutritional components of *O. bicornis* provisions.

Pollen consumed by females contained higher concentrations of phosphorus, sulphur, copper and zinc than pollen consumed by males (Filipiak et al., 2021), while male and female diets may contain similar pollen taxa mixed in different proportions (Filipiak, 2024). Differences in the plant taxa collected could explain this pattern because pollen sterol composition varies strongly among plants. Baker et al. (2025) found that related plants often had similar sterol profiles. The compound-specific results further showed that female provisions were not enriched in every sterol. At the compound level, cycloartenol and cholesterol were more strongly represented in females, whereas campesterol and β-sitosterol did not differ between the sexes. Sex-associated differentiation was therefore concentrated in some sterols rather than reflecting a general enrichment of female provisions.

### Sterol composition of diets and bees compared

When sterol composition in pollen and bees was compared, it was understood that the sterols present in a provision do not determine the composition of the developed bee. Pollen provisions and bee bodies occupied separate regions of the combined NMDS, whereas males and females overlapped within each sample type. Sterols in bees of both sexes were therefore more similar in sterol composition to one another than to the provisions. This result agrees with controlled feeding experiments in *O. bicornis*, which found a significant difference between pollen and bee sterol profiles. However, pollen treatment still explained 74% of the variation among bee profiles, showing that diet strongly influenced the bee sterolome without remaining the exact same (Martel et al., 2026). Similarly, an analysis of 22 sterols in 274 pollen provisions and 1,267 individuals from four wild bee species found that sterol composition and concentration differed between provisions and bee bodies. The authors interpreted this pattern as evidence that wild bees assimilate dietary sterols in a species-specific manner (Yang et al., 2026). Campesterol, cholesterol and β-sitosterol did not differ between male and female bee tissues. This similarity may reflect fundamental functions required by both sexes. Honeybees use cholesterol and campesterol to produce the ecdysteroids 20-hydroxyecdysone and makisterone A, respectively (Feldlaufer et al., 1986; Yamazaki et al., 2011), while β-sitosterol has been positively associated with bumblebee larval growth (Vanderplanck et al., 2014). Although these functions have not been demonstrated directly in *O. bicornis*, they provide a plausible explanation for the similarity of these sterols between the sexes. Cycloartenol was the important exception because it was more strongly represented in female diets and female bees. Its recurrence after the substantial change from provision to bee identifies it as a candidate for sex-associated assimilation or metabolism, although it does not prove either mechanism. More broadly, these results show that pollen quality depends not only on which sterols are present, but also on how developing bees metabolise and use them.

## Conclusion

Our study examined whether sex-biased maternal investment in *O. bicornis* involves not only tailoring the quantity but also the chemical composition of pollen provision, and whether such differentiation is observable in the mature bee. Nonetheless, the results showed no variation in pollen-grain density indicating that male- and female-related samples could not be differentiated only by the quantity of grains per unit mass. Their sterol compositions, however, differed, with those linked to females comprising a wider array of sterol mixtures. Pollen and bee-tissue sterol compositions overall were significantly different, indicating that the sterolome of the bee does not reproduce that of pollen. However, cycloartenol was found to be significantly higher in both female pollen diets and female bees and thus comes out as the most evident possibility for linking sex-related provisioning chemistry with the sterol profile of the mature bee. These findings shed light on how provisioning chemistry can be used as an additional axis to understand solitary bee nutrition and show that solitary bee nutrition cannot be studied based on pollen quantity alone. Overall, these results help to better understand that pollinator habitat quality cannot simply be evaluated from taxonomic diversity and floral abundance alone, given that the pollen taxa significantly differ in their nutritional and sterol contents.

## Acknowledgment

This research was funded by a BBSRC grant (UKRI3551).

## Notes

### Competing Interest Statement

The authors have declared no competing interest.

